# effectorVAR: a pipeline for tracking effector diversity and evolution across fungal genomes

**DOI:** 10.64898/2026.11.30.770197

**Authors:** Ana Margarida Sampaio, Benjamin Adjei, Daniel Croll

## Abstract

effectorVAR is a computational pipeline designed to investigate the diversity and evolution of effector genes typically found in genomes of fungal plant pathogens. The pipeline addresses a major opportunity presented by the broad availability of short-read genome sequencing data. The fully automated workflow covers data access, genome assembly, identification of protein isoforms and investigations of major sequence changes. Beyond producing draft genome assemblies, existing genome assemblies can be provided as mixed input. Assemblies are evaluated for contiguity and completeness. For each sequence query, the pipeline extracts and aligns hit sequences, optionally recovers coding sequences and assesses the intactness of discovered open reading frames. Additional analyses include the investigation of mapped read depth to affirm the presence or absence of effectors, BUSCO-based completeness analyses and transposable element annotation of regions neighboring effectors. To address concerns with potentially paralogous effector sequences, known paralogous sequences can be provided as control queries, and hits that match a paralog better than the effector are excluded from all downstream analyses. The pipeline provides a wide variety of output in different formats such as summary tables of effector isoforms, sequence alignments, phylogenetic trees, gene truncation analyses and sequence coverage data at the effector locus. To evaluate the performance of the pipeline, we analyzed short-read sequencing datasets available for major plant pathogens including *Zymoseptoria tritici*, *Magnaporthe oryzae*, and *Puccinia graminis* f. sp. *tritici*. The pipeline recovered the known effector diversity and provided genomic context to explain effector variation across strains. effectorVAR is freely available at https://github.com/crolllab/effectorVAR.

## Introduction

Effector genes encode secreted molecules that modulate host plant metabolism or suppress plant immune responses (1). Assessing their diversity among pathogen strains, however, remains challenging. Many effectors are encoded near transposable element-rich, rapidly evolving genomic compartments (2–4) and are prone to mutation, deletion and duplications (5–7), which complicates their study by PCR. The broad availability of short-read sequencing data for many pathogens opens opportunities to investigate sequence diversity in assembled sequences (8,9). These data can resolve effector diversity and evolution at the population scale, inform virulence predictions and may guide resistance breeding. The assembly of effector sequences from short-read data presents a series of challenges caused by the possibility of genome misassembly, misidentification caused by paralogous sequences or gene truncations. While these challenges can be overcome by carefully designed filtering steps, no standardized workflow exists for recovering full-length effector coding sequences and protein isoforms across panels of genome sequencing datasets.

Here we present effectorVAR, a pipeline designed to handle short-read sequencing data from querying public read repositories to producing curated results tables. At the core, the pipeline produces *de novo* assemblies with SPAdes, assembly quality controls, homolog and paralog queries based on user-provided input sequences (Figure 1). For each query, the pipeline extracts and aligns BLAST hits, recovers the coding sequence of each hit by spliced alignment, groups effector variants into isoforms, classifies each as intact or truncated relative to the query sequence, and builds effector trees to explore effector diversification. Optionally, effectorVAR generates a strain phylogeny based on BUSCO single-copy orthologs, filters out paralog hits, provides read coverage information across the query locus and annotates transposable elements (TEs) genome-wide, reporting those flanking the effector locus (Figure 1). The pipeline has been developed with Nextflow, which allows it to run reproducibly both on local computers and compute clusters (10).

**Figure 1:**
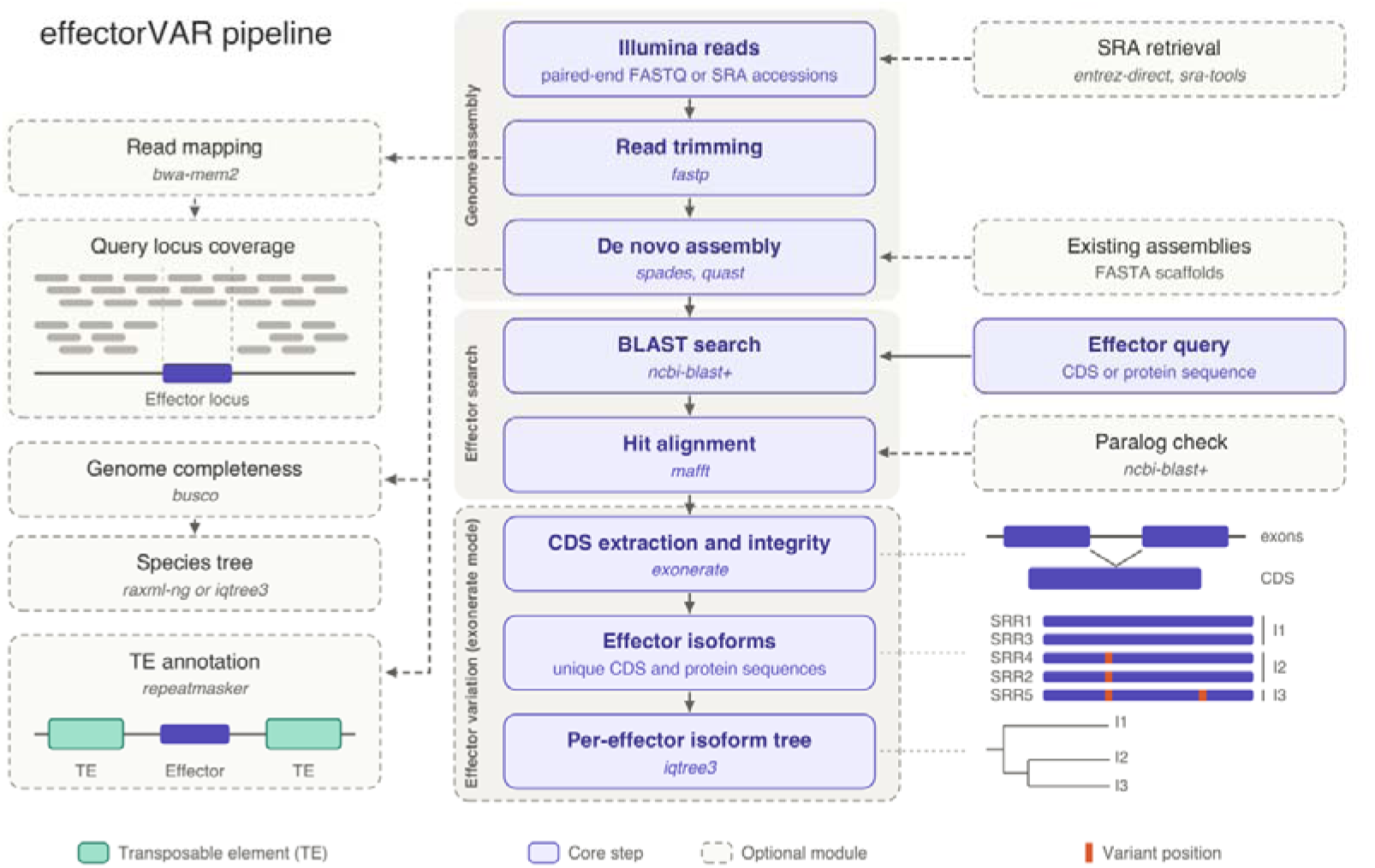
effectorVAR general workflow, including core (in purple) and optional (in grey) steps.

To showcase our pipeline, we tested three use cases of major plant pathogens with significant variation in effector sequences: (i) *AvrStb6* diversity in a set of *Zymoseptoria tritici* isolates, (ii) a three-effector screen in a diverse collection of *Magnaporthe oryzae* lineages infecting distinct hosts, and (iii) *AvrSr50* diversity in two *Puccinia graminis* f. sp. *tritici* wheat stem rust isolates with dikaryotic genomes (11–13).

## Methods and implementation

### Input data

Illumina paired-end raw sequencing data can be provided as FASTQ files, from local paths (--reads) or NCBI SRA/ENA accessions (--SRA_index), which are automatically downloaded. Accessions of runs, experiments, studies or BioProjects are resolved to individual sequencing runs with entrez-direct, and each run is downloaded from ENA when available, with the NCBI SRA Toolkit as fallback; single-end runs are also supported. In addition, assembled scaffolds can be provided as input (--scaffolds), in which case read trimming and assembly are skipped. The three input types can be combined in a single run. Query sequences of the effectors of interest can be provided as CDS or protein sequences in FASTA format (--blast_query). A single file can contain several queries, each of which is searched separately. Each query is automatically classified as nucleotide or protein, which determines the BLAST program and the Exonerate model used downstream. For CDS recovery with Exonerate, nucleotide queries must be mature coding sequences, and the run stops if a query contains in-frame stop codons.

### Raw sequence data processing and quality control

Adapters are trimmed and low-quality reads are filtered with fastp (14) using default settings, producing a table of quality metrics before and after trimming for all samples. *De novo* draft assemblies are generated for each sample using SPAdes (15) in isolate mode (--isolate), and the resulting scaffolds are used in all downstream steps. Contiguity metrics of all assemblies, including those provided as input, are obtained using QUAST (16). Optionally, genome completeness can be verified using BUSCO v6 in genome mode, with MetaEuk as the default gene predictor for eukaryote lineages (--busco_predictor), through benchmarking against near-universal single-copy orthologs from an OrthoDB lineage chosen with --busco_lineage (17).

### Effector search and isoform identification

BLAST+ (18) is used to search for user-provided effector query sequence(s) against assembled genomes, using blastn for nucleotide queries and tblastn for protein queries, with an e-value cutoff of 1e-5. For each sample, the scaffold carrying the hit with the highest bit score is retained, and all hits of the query on this scaffold are merged into a single span, so that the separately aligned exons of a multi-exon gene are recovered as one region. This span is extracted together with flanking sequence (--padding, 500 bp on each side by default) in the orientation of the query. The extracted BLAST hits are aligned with MAFFT (19) using the --auto and --adjustdirection options. Optionally, spliced alignment and CDS extraction can be performed using Exonerate (--search_tool exonerate). The query is aligned to the extracted region with the protein2genome model for protein queries or the coding2genome model for CDS queries, and the alignment is refined over the hit region (--exonerate_refine), so that exons of divergent alleles are not lost. The CDS is reconstructed from the aligned exons and translated into the protein sequence. Where gene models overlap, the best-scoring model is kept, antisense models of nucleotide queries are discarded, and models lying outside the BLAST hit span are ignored.

Each gene model is then compared with the query to detect frameshifts, premature stop codons, lost start or stop codons, non-canonical splice sites and in-frame indels. A gene running off the end of a contig, or into an assembly gap, is classified as partial rather than truncated, unless it also carries a deletion or an open reading frame (ORF) mutation. A missing segment that is found on the contig outside the reading frame is reported as an ORF mutation (e.g., an unbridged frameshift or a retained intron), whereas a segment that is absent although the contig continues is reported as a nucleotide deletion. In addition, each gene model is translated from its first codon to determine where the encoded reading frame actually ends: at the expected stop codon, prematurely, after a read-through, or at the contig end. Each sequence is thereby classified as full-length, truncated, extended (stop codon lost only) or partial.

The output assigns sequential isoform IDs to each unique CDS and protein sequence identified for every query. Isoforms are numbered by frequency: isoforms carried by at least one intact sequence come first, ordered by the number of samples carrying them, followed by the query reference if no intact sample shares its sequence, and finally by isoforms found only in truncated, extended or partial sequences. Intact sequences are reported in a dedicated table, and a second table lists all sequences, including truncated ones and samples without a hit, with their classification, the causes of truncation and a codon-level summary. A further table describes each mutation with its class, position in the query, contig coordinates and the affected codons and residues. Isoform trees showing effector diversification are also generated for each query using IQ-TREE (20), together with trees of the BLAST hits, CDS and proteins of all samples. Trees are inferred with automatic model selection (-m MFP) for alignments with at least three unique sequences, with 1000 ultrafast bootstrap replicates when at least four unique sequences are present, and isoform trees are drawn midpoint-rooted with the R package ape. The minimum sequence coverage required for sequences to be included in these trees can be customized by users: sequences with residues in less than a set proportion (--min_align_prop, 0.8 by default) of the core alignment columns are excluded. Core columns are those occupied by the query reference or, in alignments without it (e.g., the isoform alignments), by at least half of the sequences, so that a single long outlier, such as a hit carrying a TE insertion, does not exclude all other sequences. The query reference is always retained.

### BUSCO species tree

If BUSCO single-copy orthologs have been generated, the --phylo_tree option builds a maximum-likelihood phylogeny from them using RAxML-NG (21) or IQ-TREE (20). Single-copy BUSCO proteins found in at least two samples are randomly subsampled, aligned gene by gene with MAFFT and concatenated into a partitioned supermatrix. RAxML-NG, the default, applies an LG+G model to each partition and computes 200 bootstrap replicates, whereas IQ-TREE selects the best-fitting model for each partition (-m MFP) and computes 1000 ultrafast bootstrap replicates; RAxML-NG requires at least four samples, whereas IQ-TREE builds a tree from three samples and bootstraps from four. The number of BUSCO genes randomly selected for the supermatrix can be adjusted by the user (--busco_subsample; 100 genes by default, or all genes).

### Paralog queries and filtering

If known paralogs of the queries are supplied in a FASTA file, the --query_paralog option checks whether hits correspond to a known paralog of the query. Paralogs are named after their query (e.g., GeneA_paralog1) and must be of the same sequence type. They are searched against every assembly with the same BLAST program and settings as their query, before the hit extraction. Each BLAST hit is assigned to the reference sequence (query or paralog) that scores highest at its position, and the hits of each reference on a scaffold are grouped into copies, which are split where a hit of another reference lies in between (e.g., in tandem arrays). The query copy to be extracted is then chosen among the query’s own copies only, and it must also outscore every paralog over its full span, based on the summed bit scores of non-overlapping hits. Samples in which the query matches only paralog loci are reported as paralog-only and are excluded from hit extraction, alignments, trees, CDS analyses, isoforms and the TE summary. Hits are retained but flagged as ambiguous when the second-best reference reaches at least 95% of the query’s bit score at the locus (--paralog_ambiguous_ratio). Finally, the flanking region extracted around a hit stops short of neighboring paralog copies, which are also masked during the CDS integrity check, so that Exonerate can neither model a paralog nor fuse it with a truncated query copy.

### Query locus coverage

If a reference genome is provided (--reference_genome), trimmed reads are mapped to it using BWA-MEM2 (22). Alignments are filtered for a mapping quality of at least 10, then sorted and indexed with SAMtools. With --locus_coverage, read depth at the query locus is compared with the genome-wide depth to help identify potential effector deletions or copy-number variation. The query locus is identified by a BLAST search of the query against the reference genome, and for each sample the mean and median read depth over the locus, including the flanking --padding region, are compared with the mean and standard deviation of the per-base depth across the whole genome. Depth and breadth of coverage over the hit itself are further compared with the assembly results. A sample whose assembly lacks the query (no hit, or only paralog hits) but whose reads cover the reference locus (by default, at ≥30% of the genome-wide depth over ≥80% of the hit) is flagged as a coverage conflict, which can indicate an allele that failed to assemble. Samples lacking the query in their assembly are called absent when the read depth over the reference hit is below 10% of the genome-wide depth (--locus_absent_max_depth_ratio), and unresolved otherwise; breadth is not used for this call, because a single read pair can cover most of a short gene. With --query_paralog, the reference locus is discarded if a paralog scores higher there than the query.

### Transposable element annotation

Optionally, if a path to a TE consensus library FASTA file is provided (--repeat_library), all genome scaffolds are annotated with RepeatMasker using this library. TE annotation across all genome scaffolds and a summary of TEs in the query hit scaffold, including the distance between each TE and the effector, are provided. Simple repeats and low-complexity regions are excluded from this summary. Distances are measured edge to edge in base pairs relative to the Exonerate gene model, or to the BLAST hit when Exonerate is not used, in the 5’→3’ orientation of the effector: negative values denote TEs upstream (5’) of the effector, positive values TEs downstream (3’), and zero an overlap with the effector, including its introns. A second table reports, for each hit, the number of TEs on the scaffold, the TEs overlapping the effector and the nearest upstream and downstream TEs with their distances.

### Implementation and execution

effectorVAR is implemented in Nextflow (DSL2) and runs on Linux systems ranging from single workstations to high-performance computing (HPC) clusters, with Nextflow (v25.0 or later) and Singularity or Apptainer as the only requirements. The code is organized in three layers: an entry script (main.nf) declaring the default parameters, a single workflow (workflows/denovo_query.nf) connecting all steps through Nextflow channels, and more than 40 processes grouped into 29 modules, each wrapping one tool or task. Steps without a dedicated tool, such as CDS extraction from Exonerate alignments, CDS integrity classification, isoform numbering, paralog resolution and the summary of TEs near hits, are implemented as Python and R scripts. Optional modules are switched on by setting their parameter and are otherwise left out of the workflow.

Every process runs in its own container, linked to a fixed and versioned image from BioContainers, except for the R summary tables that use the rocker/tidyverse image (Table 1). Images are pulled automatically at the first run and cached locally. This avoids conflicts between tool versions and ensures that identical software versions are used across systems. The version described here (v1.0.4) is archived on Zenodo (https://doi.org/10.5281/zenodo.24681300).

**Table 1:** Software used by effectorVAR v1.0.4. All tools run from versioned BioContainers images, except R (tidyverse), which uses the rocker/tidyverse image.

| Software | Version | Use in effectorVAR |
|---|---|---|
| entrez-direct | 26.0 | Resolution of SRA accessions to runs |
| SRA Toolkit | 3.2.1 | Read download when ENA is unavailable |
| fastp | 1.4.0 | Read trimming and quality control |
| SPAdes | 4.3.0 | *De novo* assembly |
| QUAST | 5.3.0 | Assembly statistics |
| BUSCO | 6.1.0 | Assembly completeness, genes for the species tree |
| BLAST+ | 2.17.0 | Query, paralog and reference locus searches |
| Exonerate | 2.4.0 | Spliced alignment, CDS and protein recovery |
| MAFFT | 7.525 | Multiple sequence alignments |
| IQ-TREE | 3.1.4 | Per-query and isoform trees, optional BUSCO species tree |
| RAxML-NG | 2.0.4 | BUSCO species tree (default) |
| RepeatMasker | 4.2.3 | TE annotation |
| BWA-MEM2 | 2.3 | Read mapping to the reference genome |
| SAMtools | 1.25 | BAM sorting, read depth, sequence extraction |
| R (ape) | 4.5 | Isoform tree plots |
| R (tidyverse) | 4.6.2 | Summaries of read trimming and mapping |

Processing is organized per sample and, for the sequence searches, per combination of sample and query. Read download, trimming, assembly, assembly quality control, BLAST and Exonerate searches, read mapping and RepeatMasker annotation thus run in parallel across genomes, before results are gathered per query for alignment, tree building and the summary tables. Three execution profiles are provided: local and local_highCPU for single machines (4 and 16 CPUs per task, respectively), and slurm, which submits each task as a separate job to a user-specified SLURM partition (--slurm_queue). CPU, memory and walltime requests are set per process and were matched to the resources used by each tool in large runs. Processes that can run out of memory (e.g., SPAdes, MAFFT, IQ-TREE and BUSCO) are resubmitted with increasing memory, and all requests are capped by user-defined limits (--max_cpus, --max_memory, --max_time). To protect remote servers and shared storage, the number of parallel SRA downloads and read-trimming tasks is limited to 10 and 20, respectively.

Each task runs in a node-local scratch directory, and only its outputs are copied back to the Nextflow work directory. Because this directory is retained, an interrupted or extended run can be continued with the -resume option, which re-uses all completed tasks. This allows, for example, adding queries or enabling Exonerate without re-assembling the genomes. Assemblies from earlier runs can also be supplied directly as input (--scaffolds). SRA runs that repeatedly fail to download are skipped instead of stopping the run.

Before any task is submitted, effectorVAR checks that input files exist, that parameter values are valid and that options are combined with the options they depend on (e.g., --phylo_tree requires --busco_lineage). Otherwise, the run stops with an error message naming the problem. Sample names are taken from the read files, SRA run accessions or assembly files, can be renamed with a user-provided table (--SRR_sample_map), and are checked for collisions before assembly. Results are written to numbered output folders that follow the order of the pipeline steps, and each run records a trace of all tasks with their runtime and resource use. A very lightweight *Escherichia coli* dataset from the Long-Term Evolution Experiment, with the *lacZ* gene as query, a reference genome and an insertion sequence library, is distributed with the pipeline to test the installation and all optional modules. Further details on pipeline options and usage are provided in the online documentation (https://crolllab.github.io/effectorVAR/).

## Results

To showcase effectorVAR, we analyzed three different datasets. In all cases, the effector coding sequence (CDS) was used as the query, and the results were compared with previously published findings.

### AvrStb6 in Zymoseptoria tritici population

We selected a subset of 50 *Z. tritici* isolates (Supplementary Table S1) from the worldwide collection described by Feurtey et al. (9), with contrasting *AvrStb6* sequence variants (13). These included isolates carrying complete or partial *AvrStb6* sequences, sequences with premature stop codons, and isolates in which the effector is entirely absent, selected to challenge the pipeline. We screened the draft assemblies generated here for AvrStb6. The pipeline identified high isoform diversity, with 15 protein isoforms among the 42 isolates carrying an *AvrStb6* copy, distinguishing full-length proteins (eight isoforms in 35 isolates, all 82 aa as expected for the query) from seven truncated isoforms, each found in a single isolate (Figure 2A; Supplementary Table S1). Isoform truncation was mainly due to premature stop codons (five isoforms), the remaining two by a 3’ deletion and by a contig end combined with a premature stop codon (Figure 2B).

**Figure 2:**
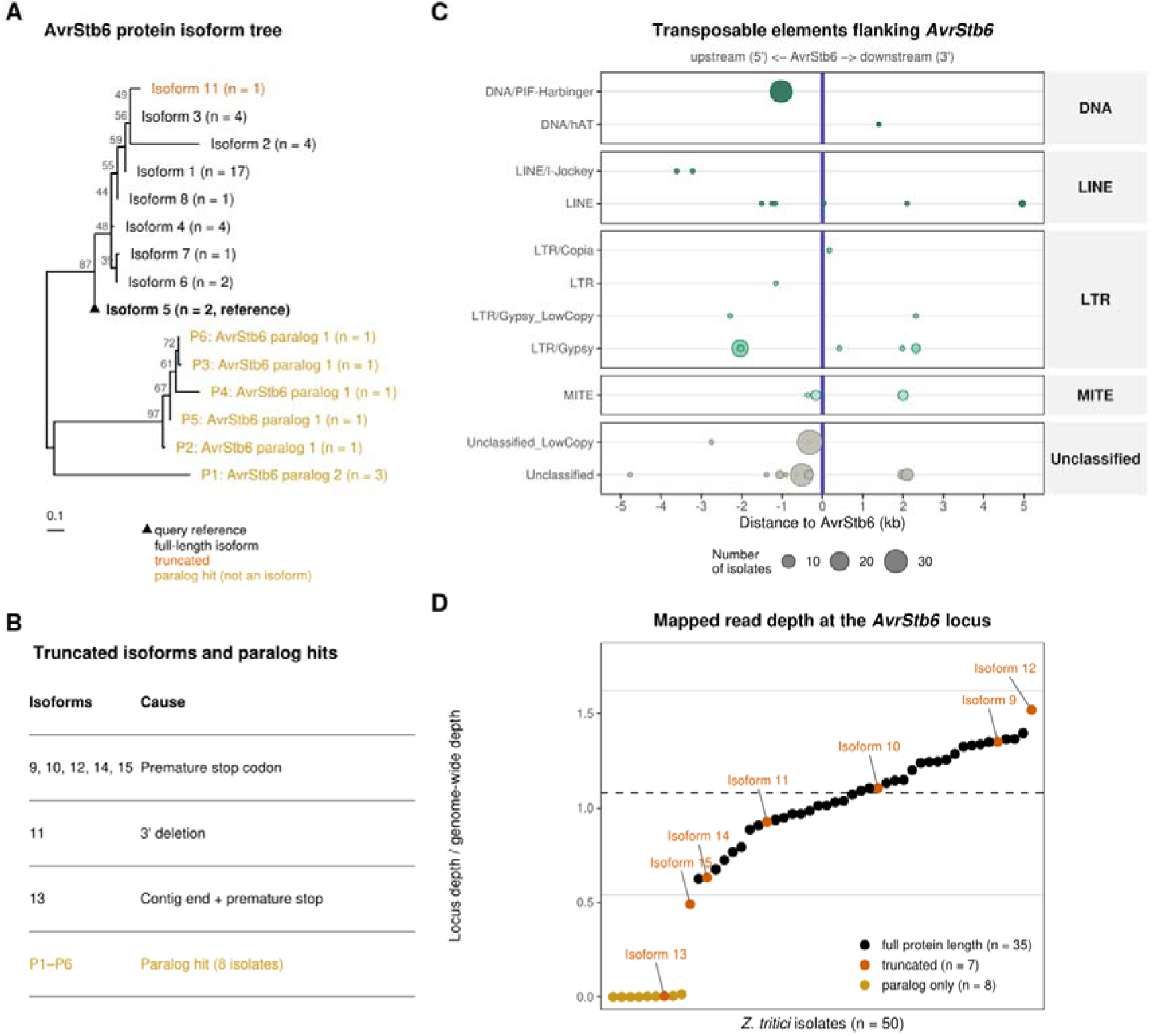
Tracking the *Zymoseptoria tritici AvrStb6* effector diversification using the effectorVAR pipeline. A) Phylogenetic tree of AvrStb6 protein isoforms. Bootstrap support values are shown at the nodes. Truncated isoforms are marked in orange and the query reference with a triangle. The BLAST hits that the paralog check assigned to a known *AvrStb6* paralog are shown in gold as paralog haplotypes P1–P6, collapsed by unique protein sequence; they are reported as paralog-only by the pipeline and are not isoforms. For display, these hits were added to the pipeline alignment and the tree was rebuilt with the same tools and settings (see Methods). Only isoforms with residues in ≥80% of the core alignment columns (default --min_align_prop; see Methods) were included in the tree. The six remaining truncated isoforms fall below this threshold and are therefore absent from the tree. B) Truncated isoforms with their cause, and the paralog hits. C) Presence of transposable elements (TEs) in a ± 5 kb window surrounding *AvrStb6* loci. Distance is summarized by TE superfamily. The circle size indicates the number of isolates carrying a specific TE superfamily. Negative bp distance values represent AVR upstream regions. D) Read depth at the *AvrStb6* locus compared with genome-wide read depth, per isolate. The dashed line marks the median ratio of the isolates carrying *AvrStb6*. Isolates carrying a truncated isoform are marked in orange and the isolates whose hits belong to a paralog in gold.

TEs tend to be located in close proximity to effector genes. For *AvrStb6*, they are known to lie in particularly close proximity, even leading to sequence disruption (13). To investigate whether the TE dynamics identified by the pipeline were consistent with previously published results (13), we ran RepeatMasker using the same curated *Z. tritici* TE consensus library (23). The pipeline successfully identified 214 TEs on the hit scaffolds of 41 isolates (Supplementary Table S2). Applying the same filtering as Sampaio et al. (13), the pipeline reproduced the previously reported pattern, with more TEs being located upstream of *AvrStb6*, and unclassified elements and MITEs being the closest to the gene (Figure 2C). The pipeline also detected a candidate TE-associated disruption in the European isolate SRR21156015 (07STF058), in which the C-terminal 14 amino acids of the query are missing and a LINE fragment lies 37 bp downstream (3’) of the truncated gene model (Supplementary Tables S1 and S2). The paralog check confirms that this copy is *AvrStb6* rather than one of its paralogs (Supplementary Table S3).

Loss of *AvrStb6* has previously been inferred from copy-number variation (CNV) calls (24). Our pipeline adds a read-depth analysis of the locus to support effector loss. The eight isolates whose only hits belong to a paralog are called absent by the pipeline, and one isolate carrying a truncated variant (isoform 13) likewise showed essentially no read depth at the locus, consistent with a full or partial deletion of the locus (Figure 2D). These isolates nevertheless carry a BLAST hit at a paralogous *AvrStb6* locus. The pipeline’s paralog check assigned five of them to *AvrStb6* paralog 1 and three to paralog 2, in every case with a wide margin (the query reaches only 33–54% of the paralog bit score; Supplementary Table S3), so that these isolates are reported as paralog-only and are kept out of the isoform tables, alignments and trees.

### AVR-Rmg8, AVR-Pi54 and AVR1-CO39 in Magnaporthe oryzae population

To test the pipeline with multiple query effectors, we selected 50 *M. oryzae* isolates from different pathotypes (Supplementary Table S4) and we screened their draft assemblies for *AVR-Pi54*, *AVR-Rmg8* and *AVR1-CO39*. We selected these effectors due to their contrasting presence/absence patterns across the *M. oryzae* phylogeny. *AVR-Pi54* was previously reported to be highly conserved across the *M. oryzae* phylogeny, whereas *AVR-Rmg8* has been lost in some Oryza pathotype (MoO) lineages, and AVR1-CO39 was largely absent from MoO genomes (12). With an effector scored as present when the Exonerate alignments reported by the pipeline covered at least 80% of the query coding sequence, *AVR-Pi54* was detected in 49 of the 50 isolates, *AVR-Rmg8* in 39 and *AVR1-CO39* in 30, including only five of the 18 MoO isolates. The pipeline reproduced this expected pattern and correctly resolved effector presence/absence across 12 different pathotypes (Figure 3A, Supplementary Table S4).

**Figure 3:**
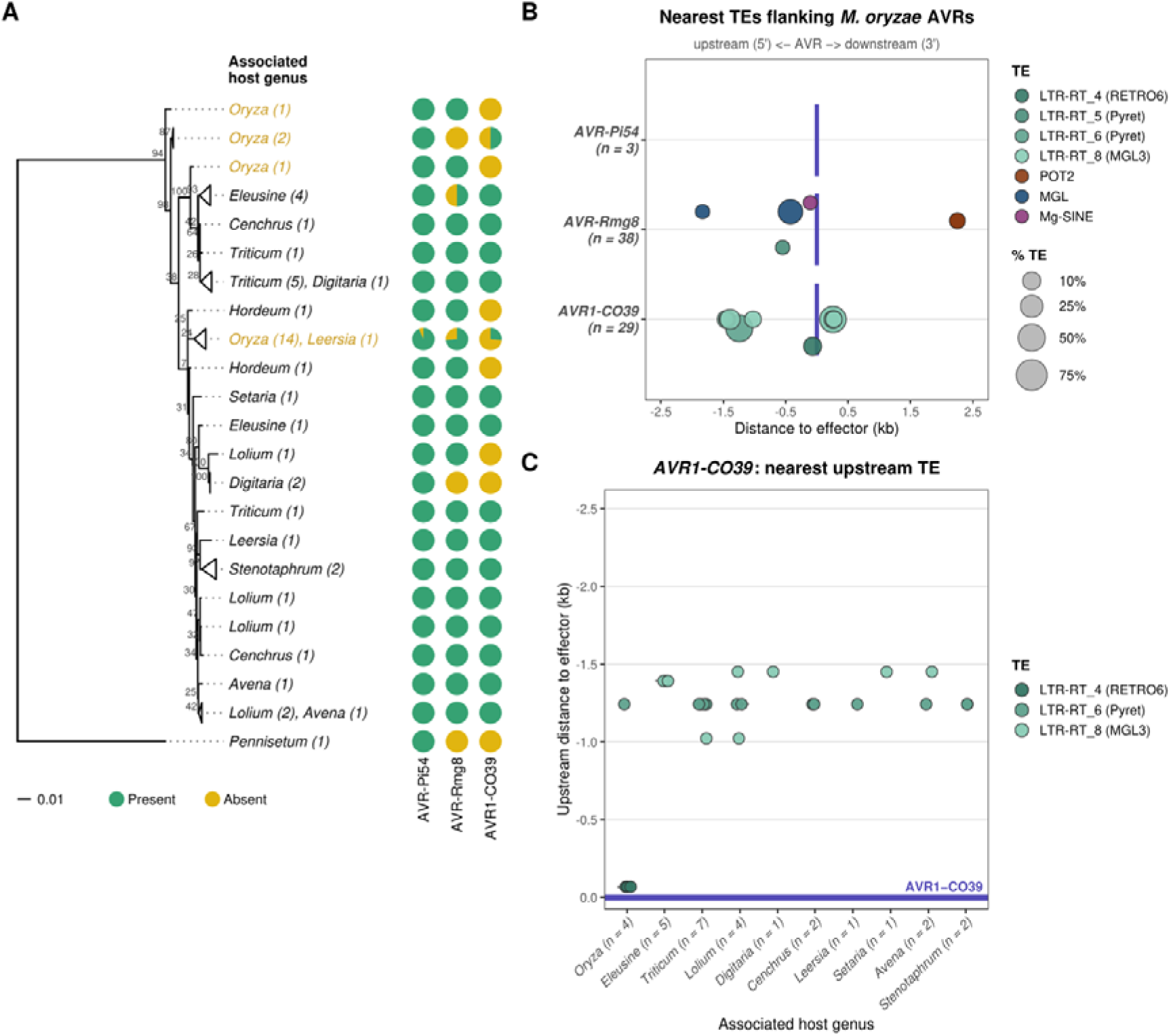
Exploring the *Magnaporthe oryzae AVR-Pi54, AVR-Rmg8*, and *AVR1-CO39* effectors using the effectorVAR pipeline. A) Effector gain and loss dynamics across Magnaporthe spp., mapped onto a phylogeny based on 100 randomly selected BUSCO genes (pipeline default). Bootstrap support values are shown at the nodes. Numbers in parentheses indicate the number of genomes. Collapsed clades that include isolates from two host genera list both genera with their number of genomes. Pie charts indicate the proportion of isolates carrying specific effectors per clade. MoO isolates are marked in gold. B) Nearest up- and downstream transposable elements (TEs) in a ± 2.5 kb window surrounding effector loci. Only isolates in which the effector was scored as present are included (B, C). The circle size indicates the percentage of isolates carrying the respective *AVR* having a specific TE present. Counts (n) indicate the number of isolates exhibiting at least one TE on the scaffold carrying the given *AVR*. Negative bp distance values represent *AVR* upstream regions. C) Nearest TE upstream of *AVR1-CO39* across M. oryzae pathotypes. Negative bp distance values represent *AVR* upstream regions. Each circle represents one isolate. Counts (n) indicate the number of isolates with TEs in the given window. Grey lines show the median position for pathotypes with at least three isolates.

TE annotation, a pipeline step run with *M. oryzae* TE consensus sequences (25), showed that the most conserved effector, *AVR-Pi54*, had no TEs within 2.5 kb, while *AVR-Rmg8* and *AVR1-CO39* showed higher TE density around the locus (TEs within 2.5 kb in 17 of 39 and 29 of 30 isolates carrying the respective effector; Figure 3B, Supplementary Table S5). *AVR1-CO39*, largely absent from MoO, had an LTR-RT_4 (RETRO6) element just 68 bp upstream in three of the five MoO isolates still carrying this effector, suggesting that the TE may have contributed to its loss in the Oryza pathotype lineage (Figure 3C). This is consistent with the findings of Sampaio et al. (12), which associated *M. oryzae* effector conservation with

### AvrSr50 in Puccinia graminis f. sp. tritici

To test the pipeline on more complex fungal genomes, we briefly examined *AvrSr50* diversity in two stem rust (*Puccinia graminis* f. sp. *tritici*, Pgt) isolates (Pgt279 and Pgt632). This dikaryotic species carries two genetically distinct haploid nuclei per isolate, which has long complicated *Avr* genotype assignment (26). As observed by Chen et al. (11), the pipeline identified an intact *AvrSr50* copy in Pgt279 and a disrupted copy in Pgt632. Here we observed that the Pgt632 copy lacks the C-terminal 47 amino acids of the query: the contig continues with unrelated sequence, in which the reading frame ends after five codons, yielding a 90-aa instead of a 132-aa protein (Supplementary Table S6), consistent with truncation at the junction of the previously reported DNA insertion (11). Because the pipeline extracts the best-scoring locus per assembly, a single *AvrSr50* copy is reported per isolate, and the alleles carried by the two nuclei are not distinguished. Overall, these results highlight the reliability of the pipeline, not only in tracking effector diversity and evolution but also in exploring the genomic context underlying effector disruption and loss.

## Conclusions

We developed a pipeline to track effector evolution in draft fungal genomes. effectorVAR is a highly efficient, automated and reproducible tool for fungal population sequencing projects, going from raw sequencing reads and query effector sequences to insights into effector diversity and evolution. The pipeline helps overcome a number of challenges detecting highly variable, truncated or duplicated effector gene variants in a transparent manner for follow-up investigations. effectorVAR relies on short-read draft assemblies, in which effectors embedded in repeat-rich regions can be fragmented or missing; such cases are reported as partial or as absent from the assembly and can be examined further with the locus coverage analysis. The accurate detection of paralogs depends on prior knowledge of such genes, hence this step requires the user to evaluate evidence of paralogy ahead of running effectorVAR. The integration of assembly quality assessments, investigation of effector loss instances and phylogenetic tree building enable users to rapidly gain key insights into their datasets. Although originally conceived to report effector gene variants, the pipeline can also be applied to any other set of genes.

## Declarations

### Software availability

effectorVAR is available for free on GitHub with documentation and a tutorial dataset (https://github.com/crolllab/effectorVAR).

### Author contributions

The study was conceived by DC with input from AMS and BA. The software was written by DC with input from AMS and BA. AMS and DC wrote the manuscript. All authors reviewed the final manuscript.

